# Modeling the Roles of Attention and Saccadic Suppression in Transsaccadic Spatial Updating

**DOI:** 10.64898/2026.12.29.777313

**Authors:** Feng Wan, Mingsha Zhang, Ning Qian

## Abstract

A mechanism for transsaccadic visual stability is forward remapping of receptive fields (RFs), or equivalently, backward updating of stimulus retinotopic positions, driven by corollary discharges (CDs) of saccade motor commands. However, this remapping or updating occurs only for attended stimuli, leading to debates on whether forward remapping is about shifting RFs or shifting attentional pointers. Here we show that these two views can be reconciled in a recent circuit model for remapping and updating. Specifically, the center-surround connectivity in the model can be reduced such that it alone cannot sustain the population activity representing the remembered position of a flashed stimulus, but requires, in addition, attentional enhancement of the activity. Then, without attention, a flash’s population activity decays away before it is fully updated across the saccade (or equivalently, remapped responses become weaker or absent). The decay could also act as a reset mechanism for memories no longer under attention. The required connectivity can be learned by training the model on transsaccadic updating of attended flashes. Additionally, training the model with persistent stimuli gated by CDs produces saccadic suppression of the stimuli because the delayed inputs from the stimuli to the circuit interfere with the predictive updating/remapping, and the suppression reduces the interference. The model predicts that across saccades, remapping/updating, attentional tracking, and saccadic suppression should all follow the CD time course and could be all driven by the CD. These results integrate remapping/updating, attentional tracking, and saccadic suppression, and suggest new functions for attention and saccadic suppression in visuomotor processing.

## 1. Introduction

Forward RF remapping is the observation that around the time of a saccade, some cells’ RFs (perisaccadic RFs or pRFs) shift in the saccade direction, driven by the corollary discharge (CD) of the saccade command (Duhamel, Colby and Goldberg, 1992; Umeno and Goldberg, 1997; Sommer and Wurtz, 2002; Wang, Fung, Guan, Wu, Goldberg and Zhang, 2016; Neupane, Guitton and Pack, 2016; Wang, Zhang, Yang, Jin, Goldberg, Zhang and Qian, 2024). Using probe stimuli flashed before the saccade onset, recent studies measured spatiotemporal properties of pRFs and found that pRFs of remapping cells shift gradually from their presaccadic (current) RF (cRF) locations to near their postsaccadic (future) RF (fRF) locations (Neupane et al., 2016; Wang et al., 2024). In the lateral intraparietal area (LIP) and frontal eye fields (FEF), the remapping process starts from about 50–100 ms before the saccade onset to about 100 ms after the saccade offset (Wang et al., 2024). Computational analyses and simulations indicate that forward remapping of pRFs is equivalent to backward updating of the population activity representing the remembered, retinotopic position of a flashed stimulus, as required for transsaccadic perceptual stability (Qian, Goldberg and Zhang, 2023; Qian, Wang, Wan, Jin and Zhang, 2026; Wang et al., 2024; Wang, Tsien, Jin, Goldberg, Zhang and Qian, 2025; Wang, Zhang and Qian, 2026).

In addition to CD-driven forward remapping, there is also attention-driven convergent or compressive remapping of RFs toward attentional loci such as the initial fixation and saccade target (Connor, Preddie, Gallant and Van Essen, 1997; Tolias, Moore, Smirnakis, Tehovnik, Siapas and Schiller, 2001; Zirnsak, Steinmetz, Noudoost, Xu and Moore, 2014; Neupane et al., 2016; Wang et al., 2024). Since convergent remapping can occur without eye movements and is much weaker than forward remapping around the time of saccades (Connor et al., 1997; Tolias et al., 2001; Neupane et al., 2016; Wang et al., 2024), convergent remapping is unlikely to be directly involved in transsaccadic visual stability. We focus on forward remapping in this paper.

The above discussion might suggest a dissociation between forward remapping and attention. However, experimental evidence indicates that CD-driven forward remapping (equivalently, backward updating) occurs only for attended stimuli (Gottlieb, Kusunoki and Goldberg, 1998; Joiner, Cavanaugh and Wurtz, 2011; Rolfs, Jonikaitis, Deubel and Cavanagh, 2011; Mirpour and Bisley, 2012; Szinte, Jonikaitis, Rangelov and Deubel, 2018). For example, Joiner et al. (2011) used some distractor dots to reduce attention to the single dot for measuring pRFs in each trial, and found that forward remapped responses in FEF are reduced. Rolfs et al. (2011) asked subjects to make successive saccades to two (targets) of six Gabor stimuli. Their results suggest that remapping/updating occurs only near the two targets, the attentional loci, but not the other stimuli. These findings have led to the proposal that forward remapping may not be about RF shifts (or equivalently, transsaccadic updating of stimulus retinotopic positions), but for tracking of a few attentional pointers across saccades (Cavanagh, Hunt, Afraz and Rolfs, 2010). The proposal is attractive because LIP not only is a key remapping area but also has a priority or saliency map for attention (Bisley and Goldberg, 2003; Cavanagh et al., 2010).

In this study, we show that transsaccadic remapping/updating and attentional tracking can be unified in a recent circuit model for remapping/updating (Qian et al., 2026; Wang et al., 2024, 2025). The model (Fig. 1) uses symmetric, center-excitation/surround-inhibition connections to store a relevant stimulus’ location as a sustained population activity among cells tuned to different retinal locations. This memory activity bump is updated backward across each saccade as a wave by CD-gated directional connections (Wang et al., 2016; Alkan, Morris and Bisley, 2026; Wang et al., 2024, 2025). Gradual forward remapping of RFs is exactly equivalent to gradual backward updating of the corresponding population activities and the associated stimulus positions (under the assumption that decoders always consider cells’ activities as evidence for a stimulus in their classic RF locations) (Qian et al., 2023; Wang et al., 2024, 2025). The cumulative effect of the backward updating across the saccade is a subtraction of the saccade vector from a stimulus’ presaccadic retinotopic position to produce its correct postsaccadic retinotopic position, thus achieving transsaccadic perceptual stability. Here we show that with a small modification, the model can explain the aforementioned influence of attention on forward remapping and backward updating. We also introduce CD-modulation of stimulus inputs to the remapping/updating circuits and show that saccadic suppression of the stimulus inputs facilitates predictive updating across saccades. Overall, our work reconciles different interpretations for remapping/updating and suggests new functional roles for attention and saccadic suppression in transsaccadic visuomotor integration.

**Figure 1:**
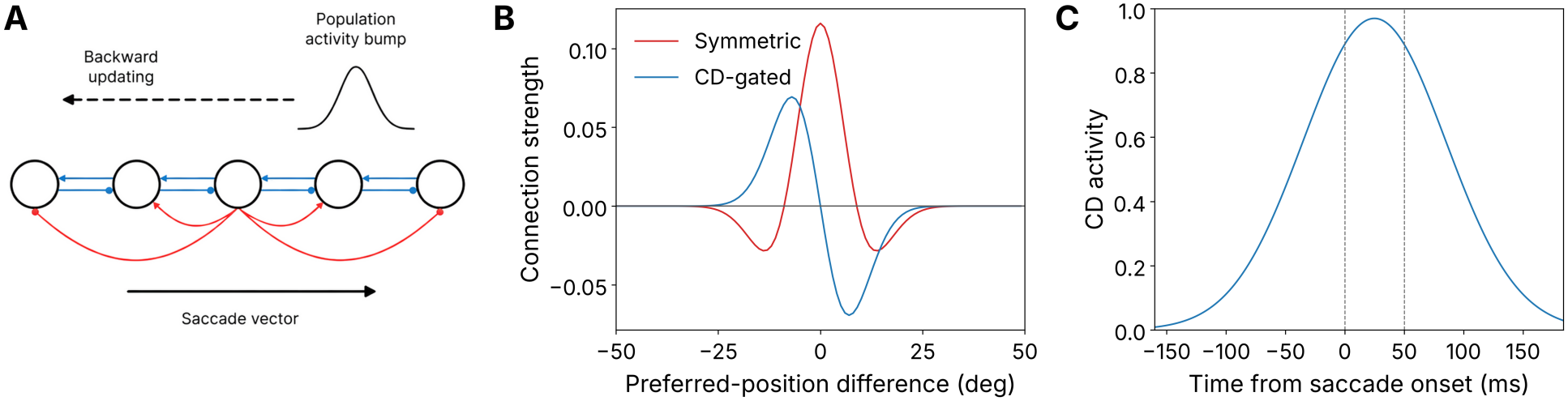
Circuit model of transsaccadic spatial updating. (A) Schematic of the recurrent circuit. Open circles represent neural units tuned to different retinotopic positions. Connections ending in arrowheads are excitatory, whereas connections ending in filled dots are inhibitory. Symmetric center-excitation/surround-inhibition connections (red) maintain a population activity bump representing a stimulus’s retinotopic position. CD-gated directional connections (blue) shift this bump opposite to the saccade direction. The solid black arrow indicates the saccade vector, and the dashed black arrow indicates the direction of backward updating. (B) Spatial profiles of the symmetric (red) and antisymmetric (blue) connections gated by CDs of rightward saccades. (C) Time course of the CD signal, centered at the saccade midpoint. Dashed vertical lines mark saccade onset and offset. A Gaussian is used here but many other forms work too.

## 2. Method

The circuit models and their training were similar to what we published previously (Wang et al., 2024, 2025; Qian et al., 2026). For the same architecture, we simulated a model with pre-specified connectivity patterns, and trained models to learn connectivity patterns automatically under various conditions. For the pre-specified model, we examined how reducing recurrent connection strengths affected the maintenance and updating of memory activities and whether attentional enhancement could compensate for the reduced connectivity. For the trained models, we focused on how attentional modulation of stimuli and CD-gating of visual inputs allowed the training to generate the desired connections automatically.

### 2.1 Pre-specified circuit model

We started with the model and its parameters in Wang et al. (2025). Since remapping and updating are along the saccade axis, we needed to consider only the one dimension of this axis, which we designated as horizontal. We simulated a one-dimensional array of 100 LIP/FEF units covering 100^*◦*^ of horizontal retinotopic space. Each unit was governed by

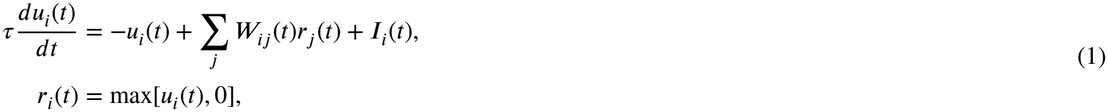

where *u*_*i*_(*t*) and *r*_*i*_(*t*) denote the membrane potential and firing-rate activity of the unit at position *x*_*i*_, respectively, *τ* is the time constant, *W*_*ij*_(*t*) is the recurrent connection strength from unit *j* to unit *i*, and *I*_*i*_(*t*) is the feedforward visual input.

Recurrent connectivity consisted of two components. The first was symmetric center-excitation/surround-inhibition connectivity, modeled as a weighted difference of Gaussians:

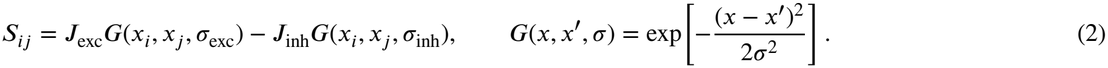

We used *J*_exc_ = 0.8, *σ*_exc_ = 7^*◦*^, *J*_inh_ = 0.684, and *σ*_inh_ = 7.8^*◦*^. The second component comprised directional connections gated by the saccadic CD. For a rightward saccade, these connections were proportional to the spatial derivative of the excitatory Gaussian, providing excitation to the left and inhibition to the right. (For a leftward saccade, the CD-gated connections reversed the signs.) The effective connectivity was therefore

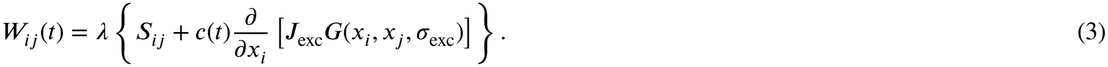

We compared the original connectivity in Wang et al. (2025)(*λ* = 1) with reduced connectivity (*λ* = 0.7) uniformly scaling both symmetric and CD-gated antisymmetric connections across the network. Since the memory activity for remapping/updating is maintained by the symmetric connections and the associated attractor dynamics (Zhang, 1996), we also scaled only the symmetric connections and obtained very similar results.

Attention multiplicatively enhanced the activities of units around the current population maximum (the stimulus position) according to

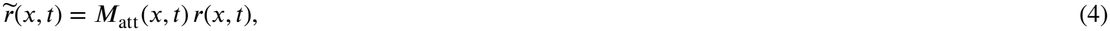

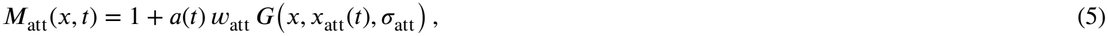

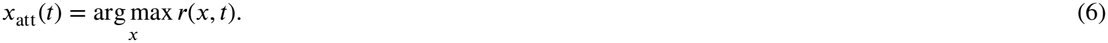

where *w*_att_ and *σ*_att_ determine the strength and spatial extent of attentional enhancement, respectively, and *a*(*t*) controls its time course. The attentional center, *x*_att_(*t*), was determined from the population activity immediately before each update, allowing attention to follow the evolving activity bump representing the retinotopic position of the stimulus.

We simulated three conditions: original connectivity without attention, reduced connectivity without attention, and reduced connectivity with attention. We set *a*(*t*) = 0 in the absence of attention and *a*(*t*) = 1 in its presence, with *w*_att_ = 0.43 and *σ*_att_ = 15^*◦*^. The attentional strength was chosen to approximately match the peak population activity in the original circuit.

The CD signal was a Gaussian function of time centered at the time of the saccade midpoint,

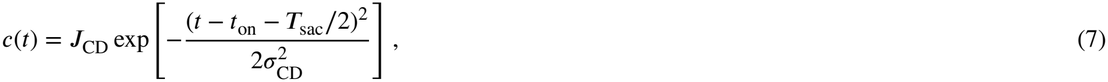

with *J*_CD_ = 0.97 and *σ*_CD_ = 60 ms. Saccade onset was set to *t*_on_ = 160 ms and duration to *T*_sac_ = 50 ms. We presented a transient visual input with a Gaussian spatial profile centered at *x*_0_ = 6^*◦*^, with peak amplitude *J*_in_ = 0.5 and spatial standard deviation *σ*_in_ = 5^*◦*^. The input was present during the first 50 ms of the trial and was zero thereafter.

Simulations lasted *T*_trial_ = 345 ms, with *τ* = 30 ms and a forward-Euler integration step of Δ*t* = 1 ms. The membrane potential and firing-rate activity were initialized to zero.

### 2.2 Trained circuit model

The circuit model is a recurrent neural network (RNN), and we trained it on the task of transsaccadic updating to investigate whether the required recurrent connections could be learned automatically. The RNN consisted of a visual input layer and a recurrent LIP/FEF layer, each with the same number of units (*N* = 100) and spatial extent as the circuit model above. Fixed one-to-one connections with unit weight linked the two layers, and recurrent population activity served directly as the network output. Recurrent connectivity comprised a CD-independent matrix *W*_0_ and two matrices *W*_1_ and *W*_2_, gated by the CD signals for the left and right saccades, respectively. The RNN followed the same dynamic equations, with the same time constant, time step, trial duration, saccade onset and duration, CD signal, and zero initial state as the pre-specified circuit model but with all recurrent connections randomized initially.

#### Inputs and outputs for training

Visual inputs were the same Gaussian spatial profile, amplitude, and width as for the pre-specified circuit model. We considered transient and persistent stimuli, each with starting center positions covering units 25 through 74 and with two opposite updating directions. Transient inputs were present during the first 50 ms, as in the pre-specified circuit model, whereas persistent inputs remained present throughout a trial. During a saccade, the eye trajectory was assumed to follow a logistic profile, *ℓ*(*x*) = 1/[1 + exp(−0.53*x*)], shifted and scaled to progress from zero to *D* = 25^*◦*^ over the saccade duration. For persistent stimuli, changes in retinotopic input position were delayed by Δ_vis_ = 50 ms relative to the eye trajectory, to account for the latency between the retina and LIP/FEF. The input displacements were therefore applied from *t*_on_ + Δ_vis_ onward, followed by a constant final position. As we show later, the conflict between the delayed inputs and predictive updating of the outputs was responsible for the RNN to learn saccadic suppression of the inputs.

For each input, the target (desired) output for training was a Gaussian population activity bump with a unit amplitude and the same width as the input, being updated from the initial retinotopic position in the opposite direction of the saccade according to the CD signal (Wang et al., 2024, 2025). At each time step, the cumulative update was a fraction of *D* equal to the cumulative CD signal up to that time divided by the total cumulative CD signal. Transient and persistent trials shared the same desired output for a given starting position and update direction.

#### Attentional modulation

For the RNN trained with attention, we used the same attentional modulation of output activities as that for the pre-specified circuit model (Eq. 5), with *w*_att_ = 0.8 and *σ*_att_ = 15^*◦*^. Both parameters were fixed during training. After training, we tested the effect of attention ablation by comparing the same network with attention (*a*(*t*) = 1) and without attention (*a*(*t*) = 0) throughout a trial, holding its learned parameters fixed.

To examine attentional withdrawal in the middle of a trial, we let attention be fully active until saccade offset at *t*_off_ = 210 ms. Thereafter, attentional enhancement gradually decreased according to 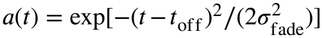, with *σ*_fade_ = 20 ms. The attentional center continued to follow the population maximum (stimulus position), and all learned parameters remained fixed.

#### CD modulation of visual inputs

The full model included a learnable scalar *k* that modulated visual input according to the CD signal:

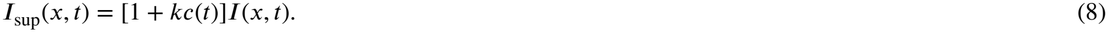

The parameter was initialized at *k* = 0 (no effect on inputs) and optimized jointly with the recurrent parameters without a sign constraint. Positive and negative values of *k* would enhance and suppress stimulus inputs, respectively. As we show later, training with persistent inputs always produced negative *k*, indicating saccadic suppression. We also obtained the same results when we initialized *k* randomly. *k* was irrelavent for the transient inputs we used because they were flashed were early and did not overlap with the CD signal in time.

After training, we examined ablation of saccadic suppresion by setting *k* = 0 throughout a trial, without changing the recurrent weights. In the full model, attention and suppression were present simultaneously during training on mixed transient- and persistent-stimuli trials. After training, we tested the same trained RNN by removing attention while retaining suppression, or by removing suppression while retaining attention.

#### Training and evaluation

The model was trained to minimize the mean squared error (MSE) between desired and actual population responses:

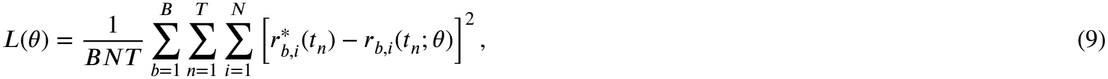

where 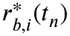 and *r*_*b*,*i*_(*t*_*n*_; θ) are the desired and actual activities of unit *i* at time *t*_*n*_ in trial *b*, respectively, θ denotes the trainable parameters, *B* is the batch size, and *N* is the number of recurrent units. The first 50 ms of the output was excluded from training loss to allow the output to build up over time.

Recurrent weights were randomly initialized from the uniform distribution 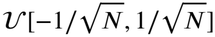, and biases retained the default initialization of the PyTorch linear layer. We optimized the three recurrent weight matrices, biases, and, if present, the *k* parameter, using Adam with a learning rate of 10^−3^ and weight decay of 10^−3^. Weight decay was applied to all optimized parameters. The feedforward identity mapping and attentional parameters remained fixed. The model was implemented in PyTorch.

We first trained the attention model on transient inputs alone, with attentional modulation of activities but without the *k* parameter. (Again, for transient inputs flashed early, the *K* parameter does not matter.) Fifty stimulus starting positions and two saccade directions yielded 100 unique trials, of which 90 were randomly assigned to training and 10 to validation. We then trained the full model on both transient and persistent inputs, with both attention and the *k* parameter present. Fifty stimulus starting position, two saccade directions, and two stimulus types yielded 200 trials. We randomly assigned 180 trials to training and 20 to validation. Both the attention and full models were trained for 900 epochs. In each epoch, we presented every training trial once in random order in mini-batches of up to 64 trials.

The recorded training error was the loss of the first mini-batch before its parameter update; validation error was evaluated immediately afterward over all validation trials. Validation error used the same MSE definition as Eq. 9, but included all time samples and all 20 validation trials.

#### Analysis of recurrent connectivity

We examined the spatial organization of the learned CD-independent and CD-gated recurrent connections by averaging connection weights between pairs of units with the same preferred-position difference.

## 3. Results

### 3.1 Reduced symmetric connectivity produces activity decay that can be rescued by attention

The dependence of transsaccadic remapping/updating on attention was typically demonstrated with brief stimuli. We first examined whether this dependence was related to the strength of the symmetric recurrent connectivity required to maintain population activity representing a stimulus’ retinotopic position after the disappearance of the stimulus (Wang et al., 2024, 2025). We reasoned that reducing the strength of the symmetric connectivity would cause the population activity bump to decay (Wang et al., 2026) before it is updated across saccades, resembling the diminished updating in the absence of attention.

To test this possibility, we performed proof-of-principle simulations based on the model of Wang et al. (2025) with pre-specified connectivity. We uniformly scaled down the strength of the symmetric center-excitation/surround-inhibition connections while preserving their spatial profile, leaving the CD-gated antisymmetric connections for spatial updating unchanged (Fig. 2A). We compared population responses to a flashed input stimulus under the original and reduced connectivity conditions.

**Figure 2:**
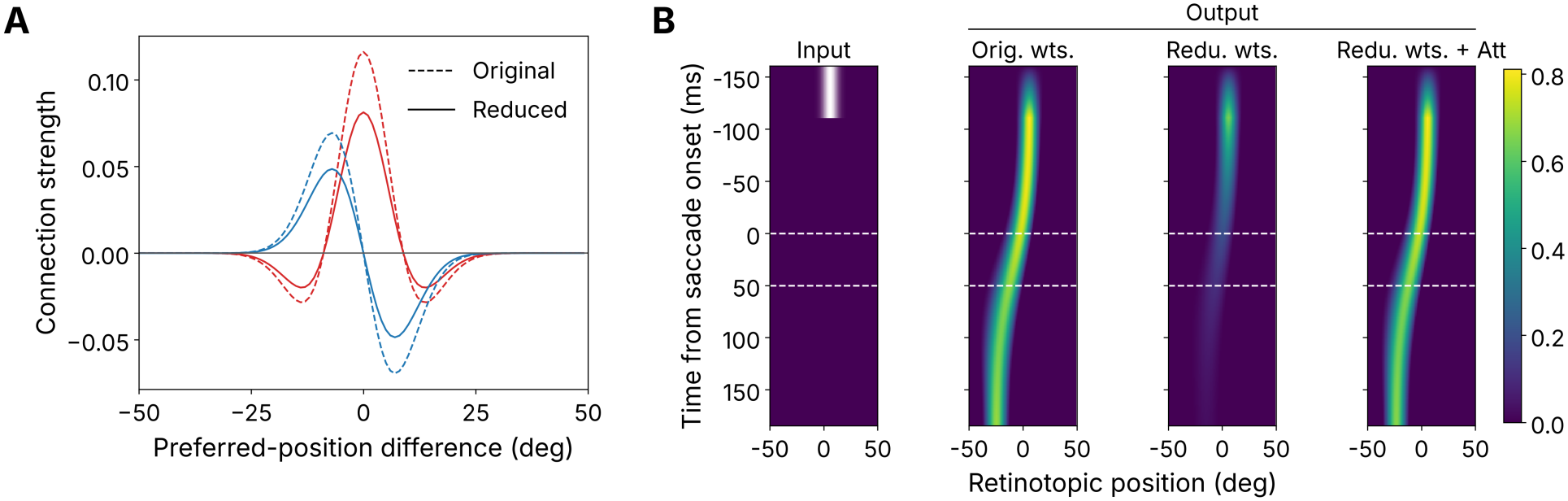
(A) Pre-specified recurrent connectivity profiles based on the model of Wang et al. (2025). Dashed red and blue curves show the original symmetric and antisymmetric connectivity patterns, respectively; solid red and blue curves show the corresponding connectivity patterns scaled to 70% of their original strengths. (B) Heatmaps of the input to the model and output activities under various conditions. In each panel, the horizontal and vertical axes represent the retinotopic space and time relative to the saccade onset, respectively. White dashed horizontal lines indicate the saccade onset and offset times. First panel: The brief visual input, shown on a separate color scale (0–0.5, dark purple to white); the color bar applies to the three output panels. Second panel: Output under the original weights (Orig. wts.) showing transsacadic updating of the activity. Third panel: Output under reduced weights (Redu. wts.) showing activity decay. Scaling down all connections and scaling down only the symmetric connections produced very similar results. Fourth panel: Output under reduced weights and attentional enhancement (Redu. wts. + Att) showing the restoration of the activity bump and its transsaccadic updating.

With the original connectivity, the visual input generated a localized population activity bump that persisted after the stimulus disappeared (Fig. 2B, second panel). Around the time of the saccade, the bump shifted progressively toward the postsaccadic retinotopic position and remained active after saccade offset, demonstrating transsaccadic updating of the stimulus position. In contrast, the reduced symmetric connectivity failed to sustain the initial population response evoked by the flash. Following stimulus offset, the activity gradually decayed, leaving only a weak residual representation by the saccade onset (Fig. 2B, third panel). The representation subsequently disappeared rather than being maintained and updated across the saccade. Importantly, the failure of updating resulted from insufficient maintenance of the population activity bump rather than the absence of the updating mechanism. We obtained very similar results when we scaled down both the symmetric and antisymmetric connections. This is expected because the CD-gated antisymmetric connections do not affect the initial responses before the CD becomes significant. Note that obviously, we could also obtain activity decay by scaling down only the excitatory part of the symmetric connections although this would change the width of the activity bump (Wang et al., 2026).

For the model with all recurrent weights scaled down, we added attentional enhancement at and around the peak of the activity bump, which represents the retinotopic position of the stimulus, at each time step. This prevented the activity from decaying and the CD-gated connectivity updated the activity bump properly across the saccade (Fig. 2B, fourth panel). The result explains the observations that forward remapping and backward updating occur only for attended stimuli. Note that the updating magnitude depends on the relative strengths between the symmetric and antisymmetric connections (Zhang, 1996). To produce the same updating magnitude as that in the original model, we added attention to the model with both the symmetric and antisymmetric connections scaled down by the same factor.

These simulations suggest that attention-dependent remapping/updating could arise from a circuit in which recurrent connectivity is insufficient to sustain population activity independently, making additional attentional enhancement necessary for maintaining the activity which can then be updated by the CD signal across saccades.

### 3.2 Reduced recurrent connectivity for explaining attention-dependent remapping/updating can be learned automatically

We next asked whether the reduced connectivity above could be learned automatically from initially randomized connections in the model. The hypothesis is that the brain might have learned the connections for sustaining and updating activities evoked by brief stimuli under attention, and without attention, the activities would decay away. The circuit model is a recurrent neural network (RNN). We trained the network on the task of transsaccadic updating (Wang et al., 2024) with attentional enhancement of activities around the stimulus location. For comparison, we also trained the same network in the absence of attentional enhancement.

For the model trained with attention to the training stimuli, we tested it with a validation stimulus not included in the training, in the presence and absence of attention to the stimulus. With attention to the stimulus, the network maintained and updated population activity, producing an output that closely followed the desired transsaccadic trajectory (Fig. 3A, third panel). Without attention to the stimulus, the same network had initial population response but could not maintain it. The activity gradually decayed after the visual input disappeared, preventing a complete update across the saccade (Fig. 3A, fourth panel). The result closely resembles that of Fig. 2 obtained with manually reduced recurrent connectivity.

**Figure 3:**
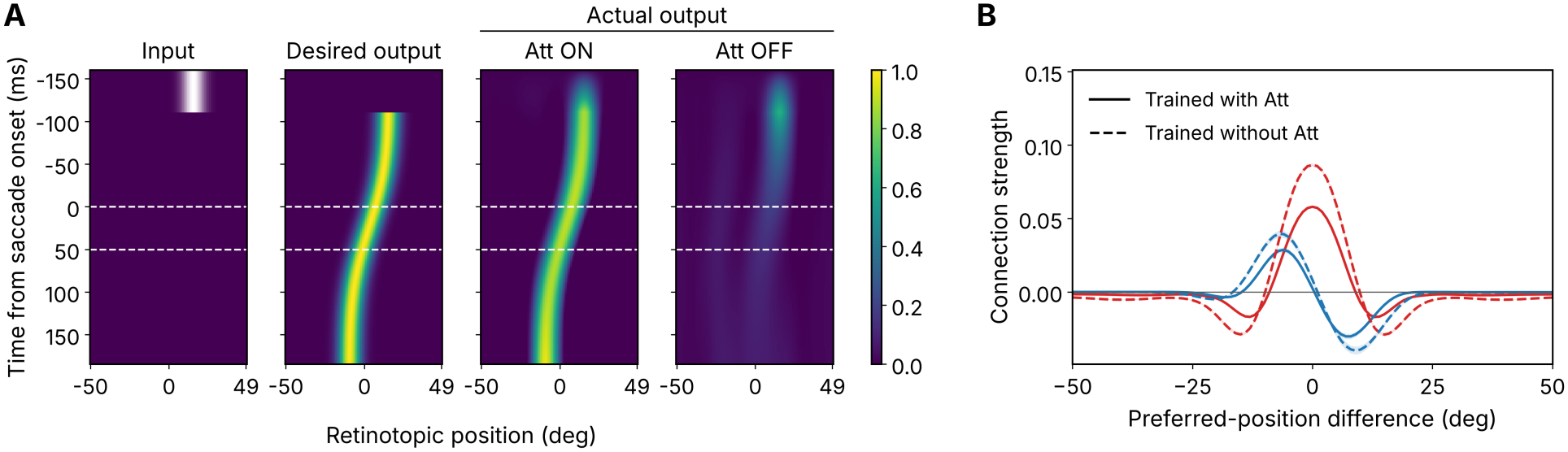
Training with attention on flashed stimuli produces reduced recurrent connectivity that explains attentional dependence of remapping/updating. (A) Heatmaps of an input stimulus, the desired output, and the actual outputs with and without attention to the stimulus. The input (first panel) is shown on a separate color scale (0–0.5, dark purple to white), and the color bar applies to the output panels. The format is identical to that of Fig. 2B. The model was trained With attention to the training stimuli and then evaluated either with or without attention to a validation stimulus (first panel). With attention to the stimulus, the actual output (third panel) closely followed the desired output (second panel). Without attention to the stimulus, the initially formed activity bump gradually decayed before complete updating (fourth panel). (B) Learned recurrent connectivity profiles of networks trained with attention (solid curves) and without attention (dashed curves). Red and blue curves represent the learned symmetric and antisymmetric connections, respectively. Only the antisymmetric connections gated by CDs for rightward saccades are shown. Shaded bands indicate ±1 standard error of the mean connection strength but are too small to be visible. Training with attention produces weaker recurrent connections, rendering the model dependent on attention for maintaining memory activities.

For the model trained without attention, the maintenance and updating of a stimulus’ population activity occurred regardless of whether the stimulus was attended. The model thus cannot explain the attentional dependence of remapping/updating. We compared the learned connections in the models trained with and without attention (Fig. 3B). Both networks developed similar overall connectivity profiles, consisting of a (nearly) symmetric center-excitation/surround-inhibition component and a (nearly) antisymmetric component, but the magnitudes of the recurrent connections were smaller in the network trained with attention. As noted above, the updating magnitude depends on the relative strengths between the symmetric and antisymmetric connections (Zhang, 1996). Because the network with attention was trained with the same updating magnitude as that without attention, a reduced symmetric connectivity forced a correspondingly reduced antisymmetric connectivity.

### 3.3 Attentional withdrawal provides a reset mechanism for memory activities

The dependence of memory activities on attention discussed above suggests that withdrawal of attention from a stimulus could reset the memory of the stimulus. To test this possibility, we used the trained model with attention and let the attentional signal be fully active throughout the saccade but gradually decrease after the saccade offset (Fig. 4B). This simulated a situation in which one first paid attention to a stimulus but shifted attention elsewhere after the saccade. The activity bump followed the updating trajectory and reached the appropriate postsaccadic retinotopic location. Then, as attentional strength decreased after the saccade offset, the population activity progressively weakened and largely disappeared by the end of the trial (Fig. 4B). Thus, attention and its withdrawal can regulate the maintenance and reset of memory representations, respectively. Although we used attentional withdrawal at the saccade offset as an example, the same memory reset mechanism could work at any time.

**Figure 4:**
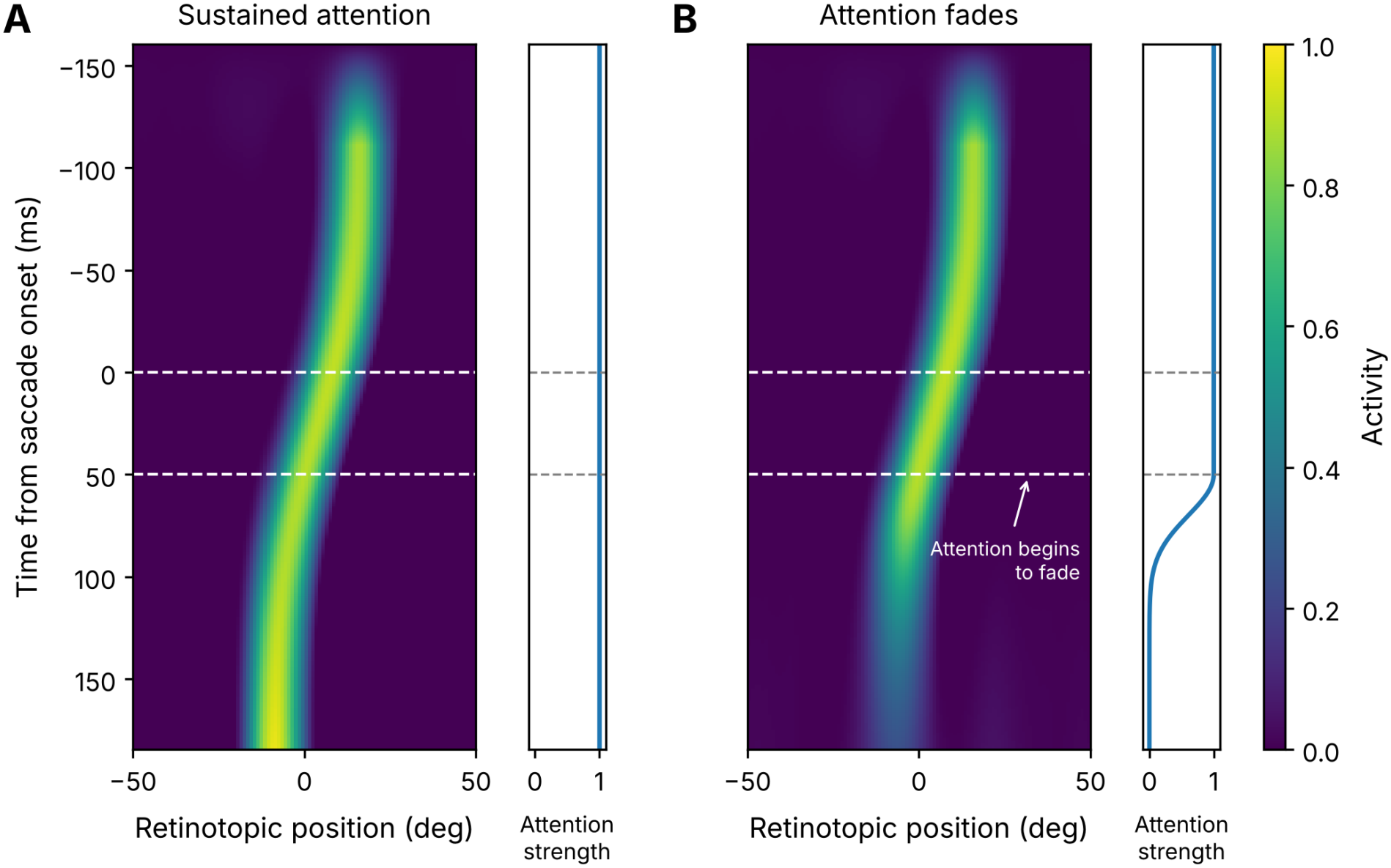
Attentional withdrawal resets memory activities in the model trained with attention. Population activity heatmap for a flashed stimulus is shown (A) when the stimulus was under attention throughout the trial, and (B) when attention gradually faded after the saccade offset. The curves next to the heatmaps indicate the temporal profiles of attentional strength. Attentional withdrawal led to activity decay, providing a reset mechanism for memory of stimuli no longer under attention.

### 3.4 CD-dependent saccadic suppression can be learned and reduces conflict between delayed stimulus inputs and predictive updating

Having simulated the role of attention in maintaining population activities of transient stimuli, we next investigated the role of saccadic suppression in transsaccadic updating of persistent stimuli. Unlike briefly flashed stimuli, persistent stimuli continue to provide visual input throughout the saccade. However, because of transmission delays, the retinotopic position of incoming visual inputs to LIP/FEF does not immediately reflect the change in eye position. Consequently, while CD-driven recurrent dynamics begin updating the population activity of a stimulus toward its postsaccadic retinotopic position before the saccade onset, the delayed visual input still reinforces the stimulus’ presaccadic retinotopic position even after the saccade onset.

Saccadic suppression could reduce this interference by temporarily attenuating stimulus inputs during the updating process. Since the updating is driven by the CD, it would be natural for the suppression to be driven by the CD as well. To test this possibility, we introduced CD-modulation of visual inputs into our circuit model, controlled by a learnable parameter *k*. Positive and negative values of *k* amplify and suppress stimulus inputs, respectively, and *k* = 0 means no change. The parameter was initialized at zero and optimized together with the recurrent connections during training on the task of transsaccadic updating. We did the training with and without attentional enhancement of stimuli’s population activities discussed above. Since saccadic suppression (negative *k*) developed through training in both cases, we report results from the “full” model that incorporated both attentional enhancement of population activities and CD-dependent modulation of inputs.

We trained the full model on transsacadic updating of both transient and persistent stimuli. We first examined the population activities after the training (Fig. 5A). For a transient input, the network maintained and updated the population activity bump when attention was present, producing a trajectory that followed the desired output. Removing attention from the same trained network caused the population activity to decay after the brief visual input disappeared, leaving only a weak representation during and after the saccade. As expected, these results are similar to those in Fig. 3.

**Figure 5:**
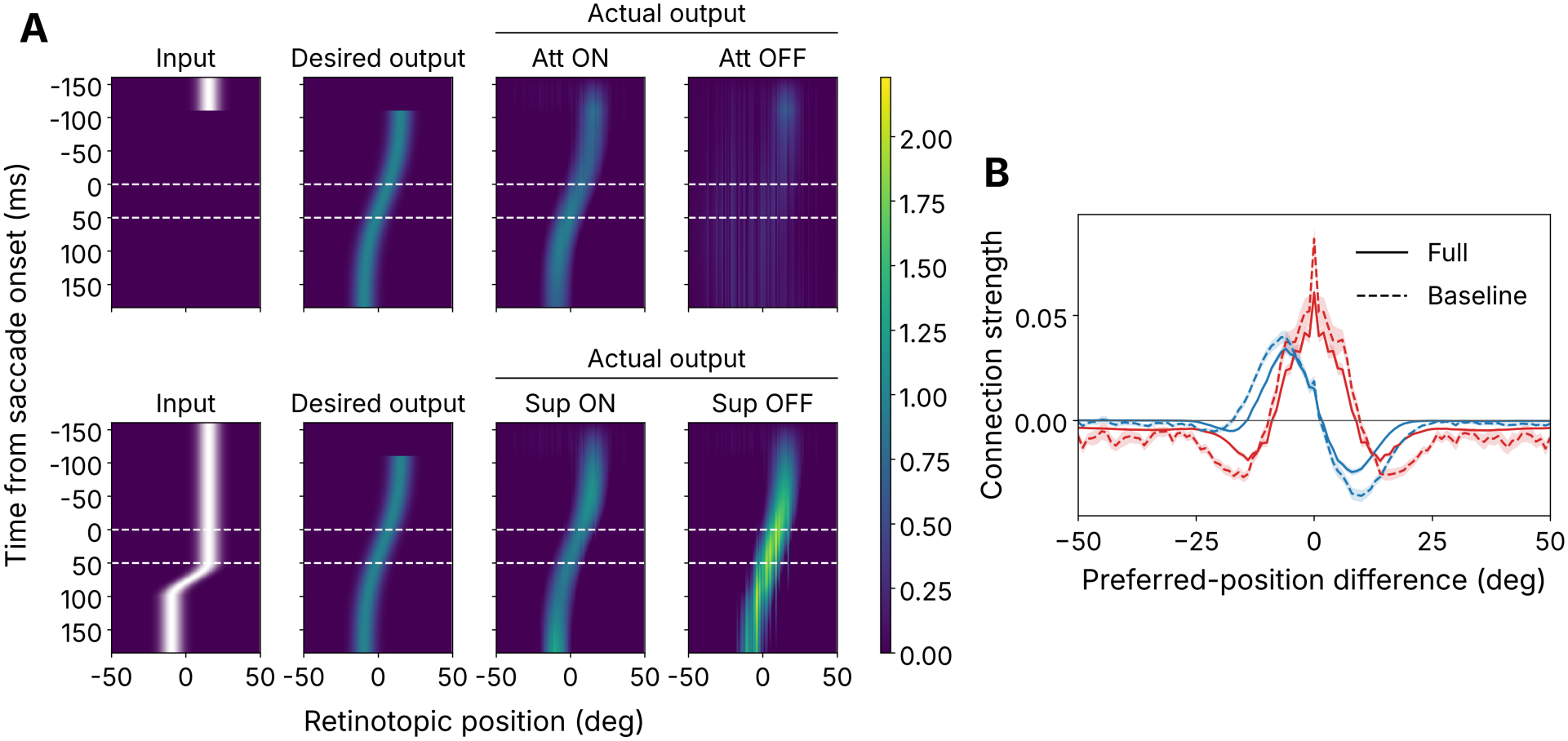
The full model combines attentional enhancement of stimuli’s population activities and saccadic suppression of stimuli’s inputs. After training, we tested the model with validation inputs not used in training. (A) Population activities under transient (top row) and persistent (bottom row) inputs. In both rows, the input (first panel) is shown on a separate color scale (0–0.5, dark purple to white); the color bar applies to the output panels. For the transient input, attention supports the maintenance and updating of the activity bump, whereas removing attention causes the representation to decay. For persistent input, CD-dependent suppression reduces interference from delayed visual input during the saccade, producing a more coherent updating trajectory than when suppression is removed. White dashed lines indicate the saccade onset and offset. (B) Learned recurrent connectivity of the full model (solid curves) and baseline model (dashed curves). Red curves indicate (nearly) symmetric center-excitation/surround-inhibition connections, and blue curves indicate (nearly) antisymmetric connections gated by the CD for rightward saccade. Shaded bands indicate ±1 standard error of the mean connection strength.

For a persistent visual input, the same network also successfully updated the population representation across the saccade (Fig. 5A). The learned *k* parameter was always negative, indicating CD-gated saccadic suppression of the input (see below). With this learned suppression, the activity bump shifted toward the postsaccadic retinotopic position despite the continued presence of delayed visual input. Removing suppression from the same trained network produced a less coherent population response around the saccade, when the delayed visual input continued to reinforce the presaccadic position while the recurrent dynamics were shifting the representation.

We next compared the learned recurrent connectivity of the full model with that of a baseline model without attentional enhancement or saccadic suppression (*k* fixed to 0) during the training phases (Fig. 5B). Both models developed similar general connectivity organization, consisting of symmetric center-excitation/surround-inhibition connections and antisymmetric directional connections, but the full model learned weaker recurrent connections, similar to the results of Fig. 3B.

Importantly, saccadic suppression in the full model emerged automatically during training rather than being imposed: the parameter *k*, initialized at zero, became progressively more negative (Fig. 6A). Indeed, we obtained similarly negative *k* after training even when it was initialized to positive values. This indicates that the network learned to attenuate visual input when it was modulated by the CD signal. The emergence of suppression suggests that reducing the influence of delayed visual input helped reduce the error, as we discuss below.

**Figure 6:**
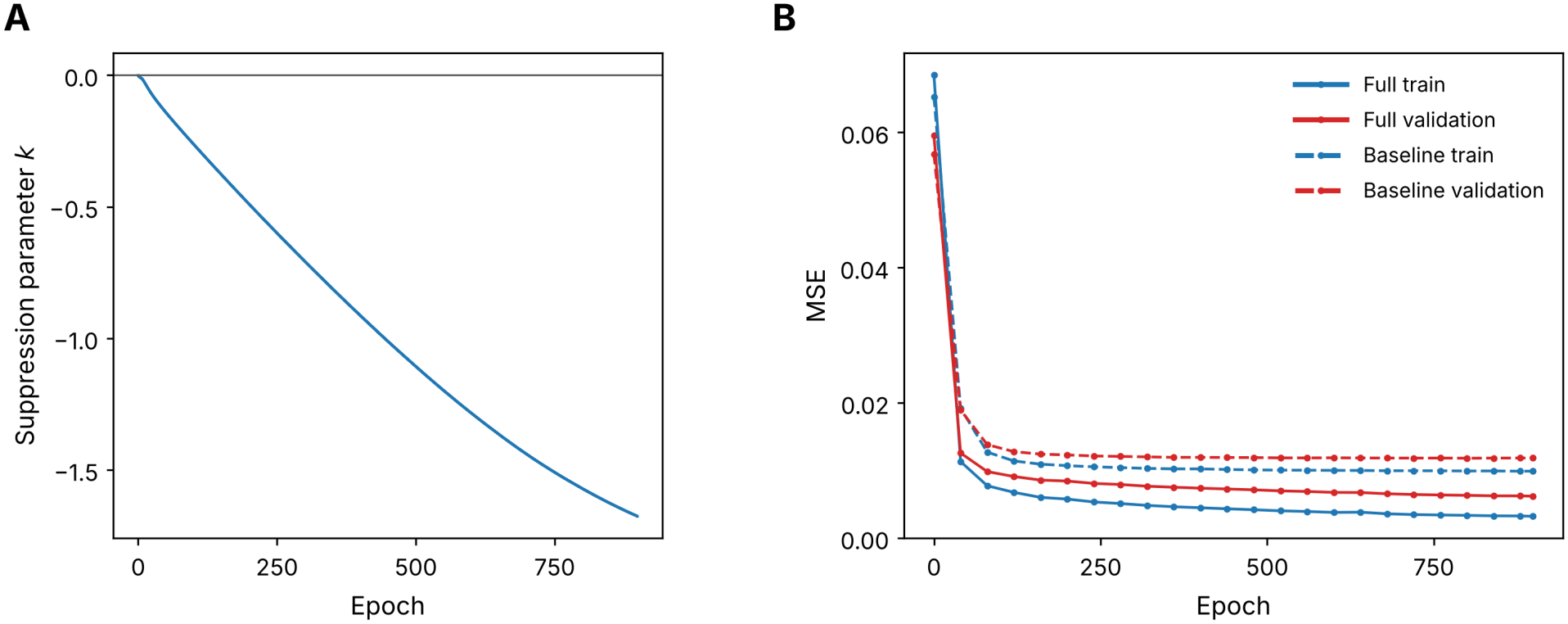
Learning of CD-dependent saccadic suppression and performance of the full and baseline models. (A) Evolution of *k* during training of the full model. The parameter was initialized at zero and became progressively negative, indicating suppression of visual input when the CD was present. (B) Training and validation (MSE) for the full model (solid curves) and baseline model (dashed curves). Blue curves show training error, and red curves show validation error. Training error was recorded from the first mini-batch and excluded the first 50 ms of each trial, whereas validation error included the entire trial.

Finally, we compared the training and validation errors of the full model with those of the baseline model (Fig. 6B). Both models showed a rapid reduction in MSE during the initial training epochs, followed by a more gradual improvement. However, the full model consistently achieved lower training and validation errors than the baseline model after the initial learning period. This performance difference indicates that incorporating CD-dependent suppression improved the network’s ability to reproduce the desired transsaccadic updating trajectories.

## 4. Discussion

In this study, we investigated the roles of attention and saccadic suppression in a circuit model for relating forward remapping and backward updating to transsaccadic visual stability (Qian et al., 2026; Wang et al., 2024, 2025, 2026). We found that the observed dependence of remapping/updating on attention can be explained by reducing the center/surround connectivity in the model. The reduced connectivity can no longer sustain the population activity representing the remembered retinotopic position of a flashed stimulus, but requires the synergy of the attentional enhancement of the activity. Then, without attention, a brief stimulus’ memory activity decays away before it is fully updated across the saccade (Rolfs et al., 2011). This is equivalent to the physiological observation that when attention to stimuli for measuring RFs is diminished in various ways, remapped activities become weaker or absent (Gottlieb et al., 1998; Joiner et al., 2011; Mirpour and Bisley, 2012; Szinte et al., 2018). The required connectivity can be learned automatically by training the model on transsaccadic updating of brief stimuli under attention. We also trained the model with persistent stimuli. When the CD signal modulates stimulus inputs to the circuit, the training always produces saccadic suppression of the stimulus inputs for different random initializations of the model parameters.

These results suggest new functional roles for attention and saccadic suppression in transsaccadic visual processing that complement traditionally assigned roles. The traditional role for attention is to reduce information overload and improve efficiency by selecting a limited number of stimuli of interest. In our model, this selection is realized by remapping/updating only the attended stimuli. A new function for attention suggested by the model is that withdrawal of attention from a stimulus resets its working-memory representation. If the center/surround connectivity in the model were strong enough to sustain a memory population activity by itself, then a separate reset mechanism would be needed to actively remove unneeded working memories. We showed that training the model to update attended stimuli generates reduced center/surround connectivity such that both the connectivity and attention are required to sustain memory activities. Then, a memory representation can be removed by withdrawing attention from it. No additional, active reset of the memory is necessary. In our model, attentional enhancement follows the stimulus’ retinotopic position during the CD-driven transsaccadic updating. The model thus predicts that attention follows the CD time course to shift in retinotopic coordinate across saccades (Golomb, Chun and Mazer, 2008). This raises the possibility that attentional tracking of a stimulus across saccades might be driven by the CD.

The traditional functional role for saccadic suppression is to prevent the perception of saccade-induced retinal motion. As we discussed elsewhere (Wang et al., 2025), this may contribute to, but is not sufficient for, transsaccadic perceptual stability because the lack of motion perception during a saccade does not update stimuli’s retinotopic positions across the saccade. There is also an issue of timing mismatch: the response latency from the retina to LIP/FEF is about 50 ms (Barash, Bracewell, Fogassi, Gnadt and Andersen, 1991; Khayat, Pooresmaeili and Roelfsema, 2009). Thus, the saccade-induced retinal motion reaches LIP/FEF at least 50 ms after the saccade onset, but saccadic suppression starts before the saccade onset (Berman, Cavanaugh, McAlonan and Wurtz, 2017; Volkmann, 1986). Our model help resolve the issue by suggesting a new function for saccadic suppression. The transsaccadic updating of a stimulus’ retinotopic position in LIP/FEF is predictive, starting about 50–100 ms before the saccade onset (Duhamel et al., 1992; Qian et al., 2026; Wang et al., 2024). However, as noted above, the retinal input from a persistent stimulus to LIP/FEF does not change position until at least 50 ms after the saccade onset. Consequently, across a saccade, the delayed change of the stimulus position in the input to LIP/FEF interferes with the predictive updating of the same position, and saccadic suppression of the input reduces the interference. The training of the model produces saccadic suppression automatically because reducing the interference improves the updating performance. Transsaccadic remapping/updating is driven by the CD of saccade motor command (Sommer and Wurtz, 2006). Then, to prevent the delayed stimulus inputs from interfering with the updating, it may be easiest to let the input suppression be driven by the CD as well, as in our model. Thus, during a saccade, the CD signal, attentional tracking, remapping/updating, and saccadic suppression should all follow similar time courses. This model prediction is consistent with the observations that both remapping/updating and suppression depend on the CD and both start before the saccade onset (Berman et al., 2017; Sommer and Wurtz, 2006). Future studies could test the prediction more rigorously by comparing the entire time courses of the CD, attentional tracking, remapping/updating, and saccadic suppression.

As noted in the Introduction, Cavanagh et al. (2010) proposed that forward remapping is about tracking of attentional pointers across saccades. Our work can be viewed as an implementation of this proposal in the circuit model for remapping/updating (Qian et al., 2026; Wang et al., 2024, 2025). Cavanagh et al. (2010) also argued that RF remapping may not involve shifting of RFs. This, however, is a matter of definition instead of a contradiction with our model or remapping data. In our model, forward remapping or backward updating is realized via lateral waves of memory activities driven by CDs. Cavanagh et al. (2010) made similar suggestions but argued that lateral activity transfer should not be considered as shifting RFs. We prefer to follow the operational definition of RFs in physiological experiments where lateral activity transfer would manifest as RF shifts.

In summary, our model explains the effect of attention on remapping/updating and provides a unified account of remapping/updating, attentional tracking, and saccadic suppression. The model suggests new functions for attention and suppression and predicts similar time courses of CDs, attentional tracking, remapping/updating, and saccadic suppression. Transsaccadic remapping/updating occurs only for a few attended stimuli presumably because they provide an efficient and sufficient representation for perceptual stability. Since only a few attended locations are represented in detail even without eye movements, as demonstrated by fixational change-blindness experiments (Simons and Rensink, 2005), it is perhaps not surprising that only a few attended locations are remapped/updated across saccades.

## Acknowledgements

This work was supported by the US National Institutes of Health/National Eye Institute (NIH/NEI; R01 EY032938) and the National Natural Science Foundation of China (32030045 and 32061143004).

